# Altered neural connectivity of phonatory and articulatory control during speech in Parkinson’s disease

**DOI:** 10.64898/2026.12.10.772869

**Authors:** Miriam Huárriz Gúrpide, Hafsa Malik, Arpita Bose, Fatemeh Mollaei

## Abstract

**Background:** Parkinson’s disease disrupts auditory–motor integration during speech. Behavioral studies suggest phonatory and articulatory control are impaired differently, but their neural correlates remain poorly understood.

**Objectives:** To characterize oscillatory power and connectivity during phonatory and articulatory auditory feedback perturbations in Parkinson’s disease, and to determine whether phonation and articulation are altered differently.

**Methods:** We recorded 64-channel electroencephalography while 21 people with Parkinson’s disease (≥12 hours off medication) and 21 age- and sex-matched controls sustained a vowel under altered auditory feedback targeting fundamental frequency (+100, +200 cents shifts) and first formant frequency (+15%, +30% shifts). We used analyses of variance and covariate-adjusted linear mixed-effects models to analyze time–frequency power and weighted phase-lag index connectivity across delta–gamma bands over frontal, central and parietal electrodes.

**Results:** Behavioral responses were heterogeneous in both groups. In Parkinson’s disease, left frontopolar–right inferior frontal delta connectivity was higher for fundamental frequency. For first formant frequency, central delta and right fronto-central low-beta connectivity were lower. Each connectivity effect survived correction in one of two models. Weaker parietal beta desynchronization in Parkinson’s disease did not survive correction.

**Conclusions:** Parkinson’s disease was associated with model-dependent connectivity differences during phonatory and articulatory perturbations. In phonation, higher frontal delta coupling may reflect greater reliance on feedback control involving prefrontal regions; in articulation, lower central delta and fronto-central low-beta coupling may reflect weaker frontal–sensorimotor coordination. These findings provide preliminary evidence that neural coordination during speech feedback control is altered differently for phonation and articulation.

## 1. Introduction

Parkinson’s disease (PD) is the second most common neurodegenerative disorder^1,2^ and directly impacts speech: up to 90% of people with PD (PwPD) show voice changes, and around 45% show articulation impairments.^3^ These features characterize hypokinetic dysarthria, the motor speech disorder of PD.^4,5^ Phonatory (reduced pitch range, monotone speech) and articulatory (imprecise consonants and vowels) symptoms are among the most common.^4–8^ Fundamental frequency (*f*₀) and first formant frequency (F₁) respectively index phonatory and articulatory control; their accurate control requires continuous sensory integration and updating, which is impaired in PD.^9–14^

Speech motor control depends on interacting feedforward and feedback processes^15^ with partly distinct neural mechanisms:^16^ feedforward control relies on learned motor commands, whereas feedback control monitors auditory and somatosensory input and corrects deviations from the expected target.^15,17,18^ In PD, degraded feedforward control has been suggested to shift the balance toward feedback-based correction.^19^

Altered auditory feedback (AAF) provides a means of probing these processes: unexpected perturbations probe feedback control and elicit rapid compensatory responses,^20^ whereas sustained, predictable perturbations engage sensorimotor adaptation by updating feedforward commands.^21–25^ In PD, *f*₀ adaptation is reduced or absent on medication,^26^ and F₁ adaptation is reduced off medication.^27^ Reflexive responses diverge: *f*₀ compensation is often preserved on medication^28^ or enhanced off medication,^10,11,13,14^ whereas F₁ compensation is reduced.^14^ These divergent profiles raise the question of whether phonatory and articulatory feedback control are disrupted through distinct neural mechanisms.

Speech control is supported by cortico–basal-ganglia and cerebellar loops, and by a cortical network.^29^ The inferior frontal gyrus interfaces phonological representations with articulatory programs,^30,31^ the supplementary motor area (SMA) and pre-SMA contribute to initiation, sequencing and feedforward control,^32,33^ and the ventral sensorimotor cortex contains somatotopic representations of the articulators.^34,35^ The superior temporal cortex monitors auditory feedback,^15,36,37^ and the supramarginal gyrus is proposed to monitor somatosensory feedback.^38,39^

In PD, this network is altered. During connected speech, PwPD show reduced striato-prefrontal effective connectivity and over-recruitment of left inferior frontal and dorsal premotor cortex;^9^ during sustained vocalization, they show reduced right dorsal premotor activation;^40^ under pitch-shifted feedback, their responses are cortically enhanced and left-lateralized,^11^ with the left SMA causally implicated.^41^ Combined AAF and electroencephalography (EEG) studies in PD have not, to our knowledge, explored the oscillatory dynamics of sustained *f₀* and F₁ feedback control; rather, they have focused on event-related potentials under brief pitch shifts.^11,41^ Whether phonatory and articulatory control are differentially disrupted, therefore, remains unknown.

Two oscillatory signatures are particularly relevant. First, in neurotypical speech, motor-cortex delta (1–4 Hz) supports temporal prediction and sampling of sensorimotor and auditory input,^42^ and increased frontal delta might reflect sensorimotor network updating after pitch errors.^43^ The shift toward feedback-based correction proposed in PD^19^ could therefore be reflected in delta dynamics during AAF.

Second, excessive beta (13–30 Hz) synchronization in the basal ganglia–thalamo–cortical circuit is an established neurophysiological signature of PD, attenuated by dopaminergic medication and deep-brain stimulation.^44–46^ In non-speech motor tasks in neurotypical participants, sensorimotor beta indexes maintenance and updating of the motor state.^47,48^ In overt speech, beta desynchronizes over sensorimotor and premotor cortices during planning^49,50^ and rebounds after discrete verbal movements.^51,52^ Beta in speech motor cortex also carries articulatory-kinematic information.^53^ In PD, however, beta expression is phase-, site- and task-dependent: on medication, preparatory beta power is elevated,^54^ and high-beta desynchronization around speech onset is weaker over medial fronto-central sites but stronger over left lateral ones.^55^ At rest and on medication, weaker beta coupling between left inferior frontal and somatomotor cortices is associated with worse articulation in PD.^56^

Speech thus allows testing whether sensory-guided motor control in PD is altered across effectors and sensory targets within a single behavior. We addressed three research questions (RQ1–3). First, do PwPD differ from controls in local oscillatory power, inter-regional connectivity, or both, during sustained *f₀* and F₁ perturbations? Second, what patterns of group differences are observed in each perturbation condition? Third, are they associated with behavioral responses and clinical severity? For F₁, given that sensorimotor beta carries articulatory-kinematic information and is inflexible in PD,^44,46^ we predicted attenuated beta desynchronization over sensorimotor cortex; given the somatosensory feedback role proposed for the supramarginal gyrus, we also predicted altered centro-parietal connectivity. For *f*₀, given frontal engagement in phonatory feedback error control,^43^ we predicted altered frontal delta connectivity.

## 2. Materials and Methods

### 2.1 Participants

An a priori power analysis (RStudio 2026.01.1.403; Posit Software, Boston, MA, USA) established that each group should include 15–17 participants to detect large effects (*d* ≈ 1.0, 80% power, α = 0.05); the achieved sample was sensitive to *d* ≥ 0.89. Forty-two native English speakers participated: 21 PwPD, recruited through Parkinson’s UK, and 21 age- and sex-matched controls, recruited through Parkinson’s UK and the University of Reading participant database (Table 1). The groups did not differ in age (Welch *t*(36.5) = −0.16, *P* = 0.874; *d* = −0.05): a Bayesian t-test^57^ provided moderate evidence for no difference (BF₀₁ = 3.3; default Cauchy prior width = 0.707).

**Table 1.** Demographic and clinical data.

| **A. People with Parkinson's disease (PwPD)** |  |  |  |  |  |  |  |  |
| **Subject** | **Age** | **Sex** | **MoCA** | **Time since diagnosis (years)** | **MDS-UPDRS-III** | **H&Y** | **DIP** | **VHI** |
|---|---|---|---|---|---|---|---|---|
| PwPD01 | 75 | M | 29 | 4 | 15 | 2 | 168 | 54 |
| PwPD02 | 70 | F | 26 | 8 | 18 | 2 | 178 | 53 |
| PwPD03 | 55 | F | 30 | 4 | 11 | 1 | 159 | 33 |
| PwPD04 | 75 | F | 29 | 4 | 1 | 0 | 232 | 0 |
| PwPD05 | 76 | M | 27 | 11.5 | 29 | 2 | 162 | 41 |
| PwPD06 | 54 | F | 30 | 2.5 | 8 | 1 | 192 | 3 |
| PwPD07 | 80 | M | 28 | 8 | 34 | 2 | 218 | 9 |
| PwPD08 | 63 | M | 30 | 5 | 9 | 1 | 152 | 61 |
| PwPD09 | 65 | F | 29 | 4.5 | 12 | 1 | 173 | 23 |
| PwPD10 | 76 | F | 28 | 2 | 30 | 2 | 185 | 29 |
| PwPD11 | 73 | M | 30 | 4 | 27 | 2 | 222 | 0 |
| PwPD12 | 81 | M | 29 | 3 | 66 | 3 | 145 | 42 |
| PwPD13 | 43 | F | 30 | 3 | 8 | 1 | 182 | 37 |
| PwPD14 | 66 | M | 28 | 7 | 13 | 1 | 140 | 49 |
| PwPD15 | 68 | M | 28 | 2 | 8 | 1 | 203 | 0 |
| PwPD16 | 59 | F | 26 | 3 | 2 | 0 | 152 | 37 |
| PwPD17 | 70 | M | 28 | 11 | 11 | 1 | 148 | 46 |
| PwPD18 | 55 | M | 27 | 1 | 10 | 1 | 144 | 9 |
| PwPD19 | 78 | F | 26 | 3 | 18 | 3 | 119 | 75 |
| PwPD20 | 67 | M | 29 | 1 | 9 | 1 | 191 | 13 |
| PwPD21 | 61 | M | 30 | 3 | 7 | 1 | 169 | 27 |
| Mean (SD) | 67.1 (10.0) | 12 M<sup>a</sup> | 28.4 (1.4) | 4.5 (3.0) | 16.5 (14.5) | 1 (0–3)<sup>b</sup> | 173.1 (29.4) | 30.5 (22.1) |
| **B. Controls** |  |  |  |  |  |  |  |  |
| **Subject** | **Age** | **Sex** | **MoCA** |  |  |  |  |  |
| C01 | 61 | F | 26 |  |  |  |  |  |
| C02 | 60 | F | 27 |  |  |  |  |  |
| C03 | 64 | F | 28 |  |  |  |  |  |
| C04 | 68 | F | 29 |  |  |  |  |  |
| C05 | 55 | F | 26 |  |  |  |  |  |
| C06 | 63 | F | 30 |  |  |  |  |  |
| C07 | 60 | M | 27 |  |  |  |  |  |
| C08 | 64 | M | 27 |  |  |  |  |  |
| C09 | 72 | M | 27 |  |  |  |  |  |
| C10 | 63 | M | 30 |  |  |  |  |  |
| C11 | 74 | M | 30 |  |  |  |  |  |
| C12 | 76 | M | 27 |  |  |  |  |  |
| C13 | 67 | M | 30 |  |  |  |  |  |
| C14 | 68 | M | 28 |  |  |  |  |  |
| C15 | 78 | M | 27 |  |  |  |  |  |
| C16 | 71 | F | 27 |  |  |  |  |  |
| C17 | 76 | M | 27 |  |  |  |  |  |
| C18 | 79 | F | 28 |  |  |  |  |  |
| C19 | 56 | F | 29 |  |  |  |  |  |
| C20 | 76 | F | 30 |  |  |  |  |  |
| C21 | 68 | M | 27 |  |  |  |  |  |
| Mean (SD) | 67.6 (7.2) | 11 M<sup>a</sup> | 28.0 (1.4) |  |  |  |  |  |

PwPD were diagnosed by a neurologist, had no concomitant neurological diagnosis and were tested OFF dopaminergic medication after ≥12-hour overnight withdrawal. Controls had no neurological, speech, language or hearing disorders. All participants had normal or corrected-to-normal vision and pure-tone thresholds ≤40 dB HL at 250–1000 Hz, adequate for prolonged vowel productions.^58^

Cognitive screening (Montreal Cognitive Assessment, MoCA^59^) was within the normal range (≥26) in all participants. PwPD showed predominantly mild motor severity (Movement Disorder Society–Unified Parkinson’s Disease Rating Scale Part III, MDS-UPDRS-III^60^; Hoehn & Yahr^61^) and mild-to-moderate self-reported voice and dysarthria impact (Voice Handicap Index, VHI^62^; Dysarthria Impact Profile, DIP^63^) (Table 1). Two raters perceptually scored dysarthria (Table S1) from *The Rainbow Passage*,^64^ with excellent inter-rater reliability (ICC [2,1] = 0.99). Severity was assessed using a 7-point scale (1 = normal, 7 = severe) for 40 speech dimensions,^5^ yielding totals of 40–280. Dysarthria was predominantly mild or mild-to-moderate (median 76, range 58–138).

The study was approved by the University of Reading Research Ethics Committee (2025-005-FM). Participants gave written informed consent and were reimbursed for their participation.

### 2.2 Experimental procedure

Participants sustained /ɛ/ for 3.5 seconds (inter-trial interval 2–3 s) while their auditory feedback was shifted upward (0.5–1 s randomized onset after voice onset) until vowel end in two parameter blocks at two magnitudes each (*f₀*: +100 and +200 cents; F₁: +15% and +30%) (Fig. 1) using Audapter (v2.1)^65,66^ in MATLAB R2022b (The MathWorks Inc., Natick, MA, USA). Magnitudes replicated prior work (F₁ shifts^14^; *f₀* shifts^10^). The larger F₁ shift approximated the difference between /ɛ/ and /æ/;^67^ the larger *f₀* shift was included because older adults sometimes have difficulty perceiving shifts ≤100 cents.^68^

**Figure 1.**
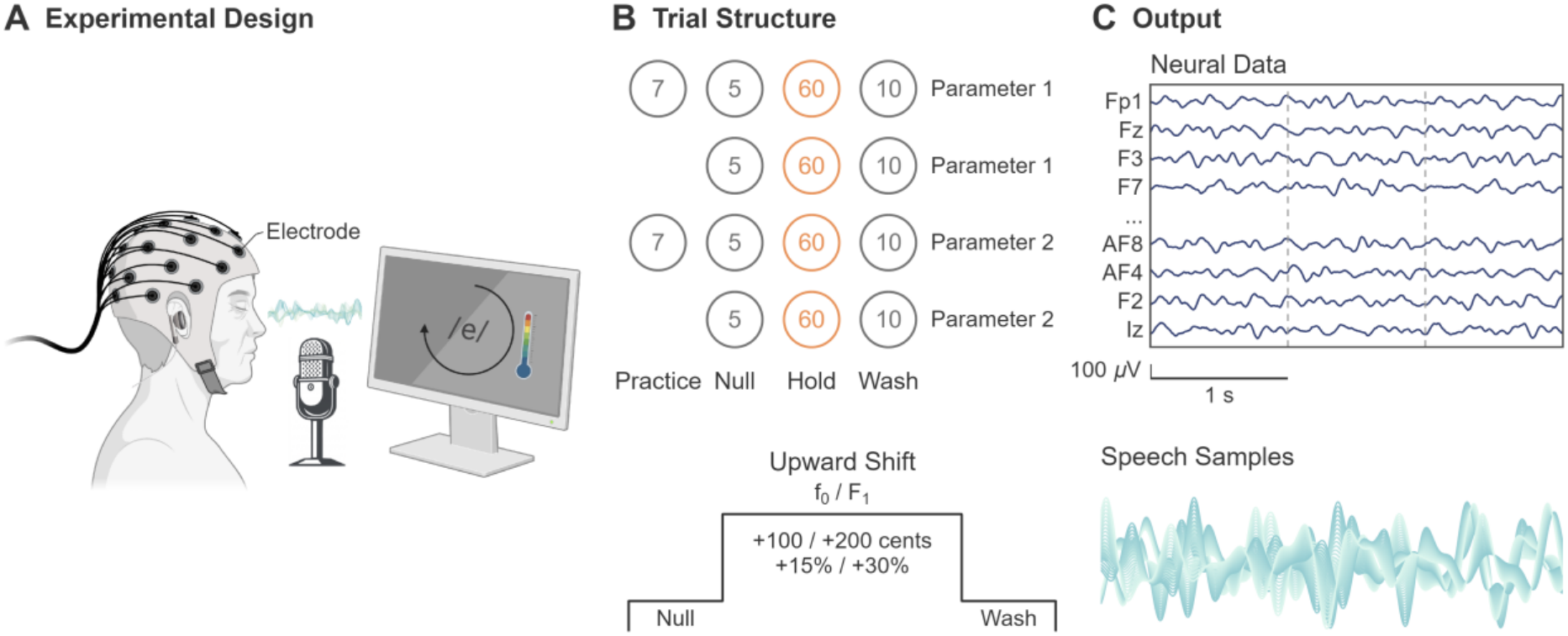
Experimental design (A), trial structure (B) and recorded output (C).

Each magnitude block comprised 75 trials: 5 null (unaltered feedback), 60 hold (same shift, predictable in direction and magnitude but not onset), and 10 washout (unaltered feedback). 7 practice trials preceded each parameter. The smaller magnitude always came first, and parameter order was counterbalanced. Speech was recorded at 44.1 kHz (microphone 7 cm from the mouth) and played back through insert earphones at 80 dB SPL; loudness was held at 65–70 dB SPL via an on-screen meter. EEG was recorded simultaneously (Fig. 1) from 64 actiCAP electrodes (10–10 layout) via a BrainAmp amplifier at 1 kHz and BrainVision Recorder (version 1.21.0303; all Brain Products GmbH, Gilching, Germany), with impedances <25 kΩ. Sessions took place in a sound-attenuated room; after EEG cap preparation, the task lasted 45 minutes.

### 2.3 Data analysis

#### 2.3.1 Behavioral measures

*f₀* (YAAPT algorithm^69^, v4.0) and F₁ (Audapter LPC output) tracks were resampled to a common 10-ms grid, time-locked to perturbation onset, expressed in cents (*f₀*) or proportional change (F₁) and normalized to each trial’s pre-perturbation mean (−200 to −50 ms). The late-window response (800–1500 ms) averaged across hold trials was the primary measure; full-window response (0–1500 ms) and absolute peak response magnitude (100– 1500 ms) were secondary.

#### 2.3.2 EEG preprocessing

EEG data were analyzed in Brainstorm.^70^ They were band-pass filtered (1–80 Hz), re-referenced to the common average and cleaned of ocular, muscular and line-noise artifacts with Picard Independent Component Analysis (orthogonal ICA^71^). Bad channels were interpolated. Epochs were time-locked to perturbation onset, detrended and demeaned. PwPD and controls retained comparable numbers of trials (out of 60: 56.5 vs. 58.8 for time– frequency; 59.0 vs. 59.7 for connectivity). Analyses focused on ten electrodes spanning the auditory–motor speech network:^29,58^ Fp1/Fp2, F7/F8, F3/F4, C3/C4, P3/P4.

#### 2.3.3 Time–frequency power

Single-trial power was computed with complex Morlet wavelets (linear 1–80 Hz in 1-Hz steps; central frequency = 1 Hz, temporal resolution FWHM = 3 s at 1 Hz) over −500 to +2000 ms, expressed in dB relative to a −200 to 0 ms baseline^58^ and averaged within theta (4– 8 Hz), alpha (8–13 Hz), low-beta (13–20 Hz), high-beta (20–30 Hz) and gamma (30–80 Hz) bands, upper limit excluded. Delta (1–4 Hz) power is reported as a sensitivity analysis and not interpreted: at 1–3 Hz, wavelet temporal resolution (FWHM = 3/f s, 1–3 s) exceeds the 500-ms pre-perturbation interval, 84% of delta baseline estimates were edge-affected (Brainstorm edge mask), and a shorter wavelet (FWHM = 0.5 s) yielded unstable estimates. Theta-band baseline estimates were largely free of edge effects (8%) but warrant caution. At frequencies ≥13 Hz, wavelet FWHM (≤230 ms) was comparable to the baseline duration.

#### 2.3.4 Functional connectivity

Weighted Phase-Lag Index (wPLI^72^; not debiased) was estimated between all electrode pairs over the 0–500 ms post-perturbation window (Fourier transform, 0.5-s window, 2-Hz resolution, zero-padded to 1-Hz bins) and averaged within delta (1–4 Hz) and the bands above, including both limits. Because this window spans half to two delta cycles, wPLI was recomputed in post hoc sensitivity analyses over 0–1000 ms, 500–1000 ms and 0–500 ms, the latter after subtracting the evoked response (each participant’s condition mean) from each trial. Group × Window and Group × Window × Magnitude effects were tested with the linear mixed-effects model (LME) described below.

### 2.4 Statistical analysis

To address RQ1 and RQ2, we examined group differences in oscillatory power and functional connectivity separately for phonatory (*f₀*) and articulatory (F₁) perturbations. Behavioral responses were characterized to contextualize the neural findings. To address RQ3, we examined associations between neural measures, behavioral responses and clinical characteristics. Across all analyses, significance was set at α = 0.05.

#### 2.4.1 Behavioral responses

Mixed ANOVAs on per-participant means and LMEs on hold-phase trials (early, mid, late) tested group, magnitude and epoch effects. Adaptation was tested as Group × trial across hold trials; washout responses were compared with the late hold phase. Participants whose block-mean late response lay >3 interquartile ranges beyond their group’s quartiles^73^ were considered outliers. Analyses were rerun without them (PwPD05 and PwPD13 for *f₀*; C17 for F₁), and effects were considered primary only when robust to excluding each outlier and all of them.

Participants were classified per block by their response to the shift: compensators opposed it, followers moved with it, and non-significant responders showed no significant change (one-sample t-tests of per-trial late-window responses against zero). Response continuity was assessed with Gaussian mixture models and Shapiro–Wilk tests.

#### 2.4.2 Neural activity

For every electrode (or electrode pair) × band × parameter cell, group differences were tested in MATLAB R2025b with (i) a 2 (Group) × 2 (Magnitude) mixed ANOVA with partial η²,^58^ and (ii) an LME with Age, Sex, MoCA and hearing status as covariates and a per-participant random intercept, effects-coded to average group differences across magnitudes. wPLI is biased by the number of trials,^72^ so connectivity effects were also tested with trial count as a covariate.

Cohen’s d was computed as PwPD – Controls. Effects surviving correction in both models are described as robust; effects surviving in one, as model-dependent. Group effects in beta power and in delta and beta connectivity were primary; other bands were exploratory.

Benjamini–Hochberg false discovery rate (FDR) correction (*q*, adjusted *P*) was applied per speech parameter across region × band × time-window cells for local power (75 comparisons; 250 at electrode level; repeated with delta as a sensitivity analysis), and per band × parameter across the 45 electrode pairs for connectivity.

#### 2.4.3 Brain–behavior and brain–clinical associations

Brain–clinical (PwPD only; Pearson for continuous and Spearman for ordinal measures) and brain–behavior correlations, restricted to beta for power and to delta and beta for connectivity, were FDR-corrected within their own families. Brain–behavior associations were deemed consistent when significant in both full-sample Spearman and outlier-excluded Pearson analyses. Group differences in correlation were tested with Fisher *r*-to-*z* within the same families.

### 2.5 Data sharing

Deidentified participant data are available to academic researchers upon reasonable request, under a signed data access agreement.

## 3. Results

### 3.1 RQ1–2: Phonatory subsystem (f₀ perturbations) f₀ Behavioral response

Late-window compensation did not differ between groups (*F*(1, 40) = 0.33, *P* = 0.566, η²_p_ = 0.008), with no effect of magnitude or group × magnitude (*P* ≥ 0.349). Responses to the +200 cents shift were smaller and highly variable, particularly among PwPD (late-window SD = 64.4 vs. 8.8 cents in controls) (Fig. 2A–B). Responder proportions did not differ between groups: participants were distributed across all three response types (Fisher–Freeman–Halton exact tests, *P* ≥ 0.393; Fig. 2E–F). Responses formed a single normally distributed continuum after excluding the two outlying PwPD.

**Figure 2.**
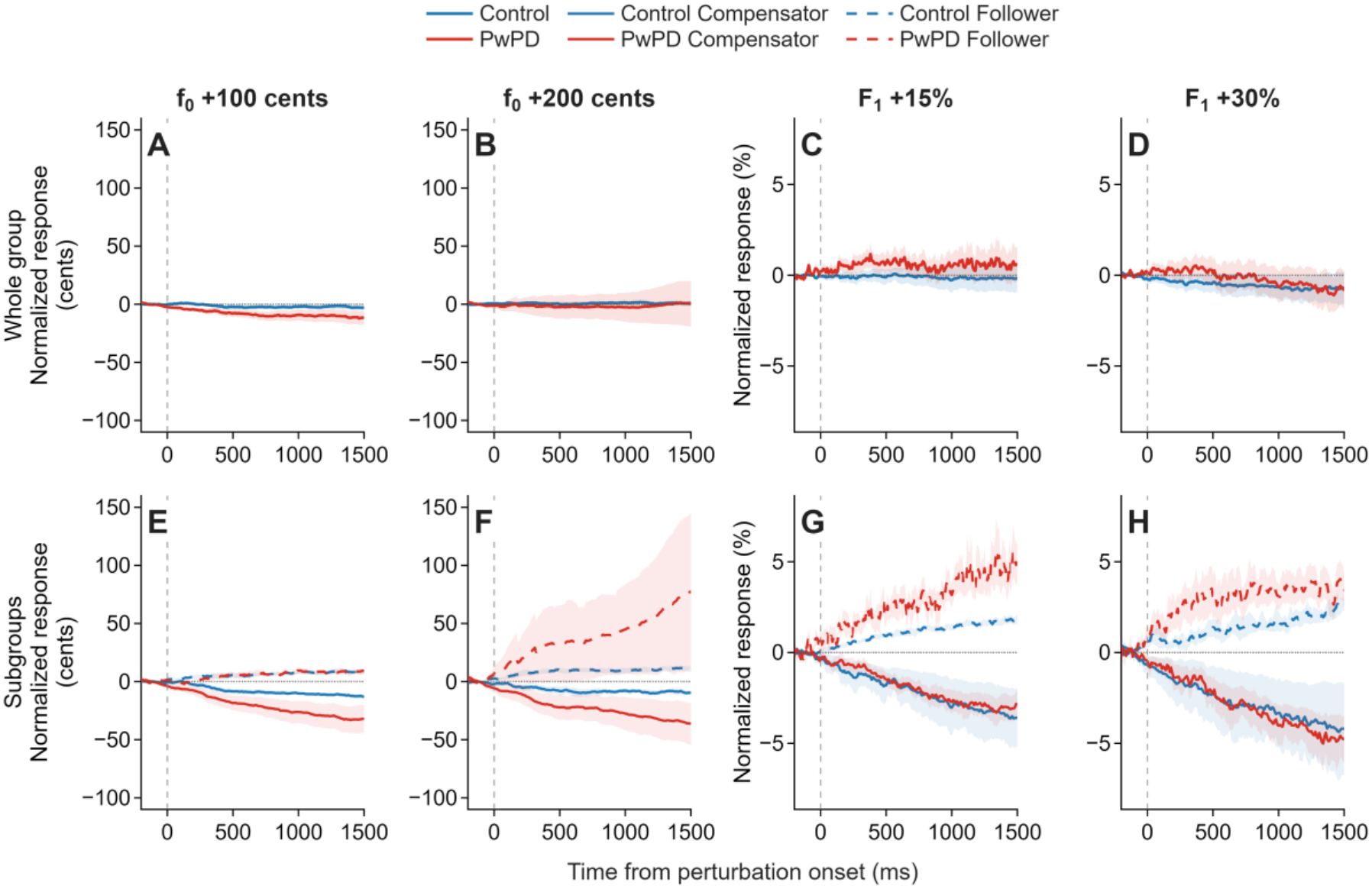
Vocal responses to sustained f₀ (+100, +200 cents) and F₁ (+15%, +30%) shifts by group (A–D) and responder subgroup (E–H; compensators, solid; followers, dashed). Negative values indicate compensation. Shading, ±1 SEM.

PwPD also showed larger *f₀* absolute peak response magnitudes than controls (*F*(1, 40) = 4.21, *P* = 0.047, η²_p_ = 0.095), but this effect did not remain significant under every outlier exclusion (*P* = 0.037–0.089) and was therefore exploratory. The signed response showed no progressive adaptation across hold trials (*P* = 0.275) and no washout after-effect (all *P* ≥ 0.378). In phase-based LMEs, the late-window response (*F*(2, 37.4) = 3.91, *P* = 0.029) and the absolute peak (*F*(2, 37.2) = 3.78, *P* = 0.032) changed differently across epochs by group, but none survived excluding PwPD13 (*P* ≥ 0.082).

*f₀ Local power (TF).* No between-group difference in event-related power survived FDR correction (minimum ANOVA *q* = 0.859; minimum LME *q* = 0.701), with or without delta.

*f₀ Connectivity (wPLI).* Left frontopolar–right inferior frontal (Fp1–F8) delta connectivity was higher in PwPD (*M* = 0.224 vs. 0.141; *d* = 1.07). This effect survived FDR correction in the covariate-adjusted LME (*P* < 0.001, *q* = 0.017) but not in the ANOVA (*F*(1, 40) = 12.00, *P* = 0.001, *q* = 0.058) (Fig. 3A–B), was robust to trial count (*P* < 0.001) and was largely preserved after evoked-response removal (*d* = 0.91). It persisted into the 500–1000 ms window at +200 cents only (Group × Window × Magnitude, *F*(1, 126) = 5.17, *P* = 0.025; *d* = 0.69 vs. −0.32 at +100 cents).

**Figure 3.**
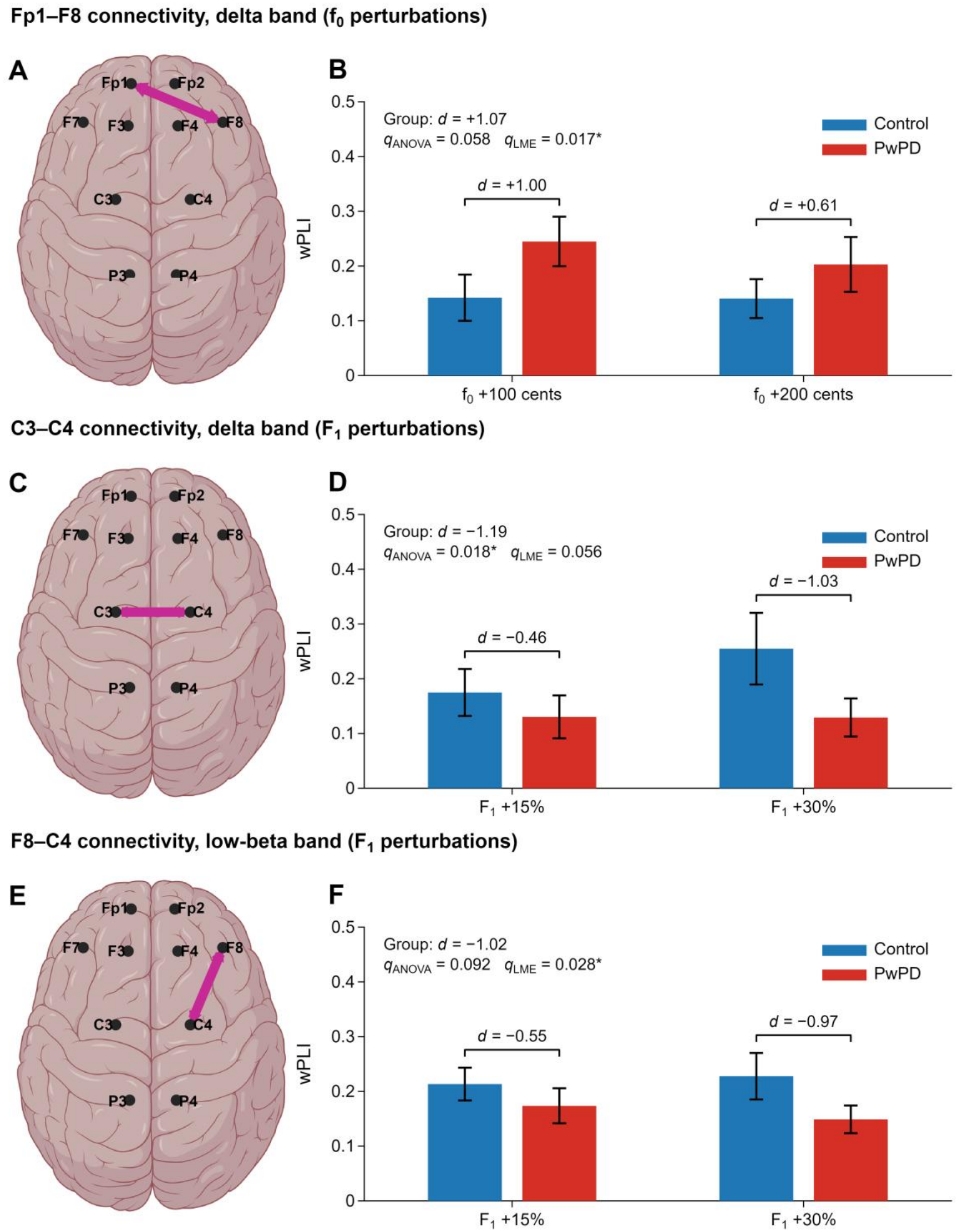
Weighted phase-lag index connectivity. Left, electrode pair; right, group means (95% CI) by magnitude. d, PwPD − controls. *q < 0.05. f₀: Fp1–F8 delta (A, B). F₁: C3–C4 delta (C, D); F8–C4 low-beta (E, F).

### 3.2 RQ1–2: Articulatory subsystem (F₁ perturbations)

*F₁ Behavioral response.* Compensation was small and did not differ by group (*F*(1, 40) = 0.19, *P* = 0.668, η²_p_ = 0.005) or magnitude (*F*(1, 40) = 2.53, *P* = 0.120, η²_p_ = 0.059). The absolute peak response magnitude was larger in PwPD (*F*(1, 40) = 5.38, *P* = 0.026, η²_p_ = 0.118); this effect was robust to excluding any outlier, singly or jointly (*P* = 0.009–0.034; Fig. 2C–D). The signed response showed no progressive adaptation across hold trials (*P* = 0.398) and no washout after-effect (all *P* ≥ 0.215). Responder proportions did not differ between groups (*P* ≥ 0.110; Fig. 2G–H), and compensators and followers formed opposite ends of a continuous distribution.

*F₁ Local power (TF).* No between-group difference survived FDR correction in the covariate-adjusted LME (minimum *q* = 0.198) or the ANOVA (all *q* ≥ 0.315), nor did any electrode-level comparison, with or without delta. Descriptively, over parietal electrodes (P3/P4), beta power decreased (desynchronized) in controls but remained near or above baseline in PwPD (Fig. 4). All ten pooled parietal beta cells (two beta sub-bands × five time windows) were in this direction (*d* = 0.40–0.81).

**Figure 4.**
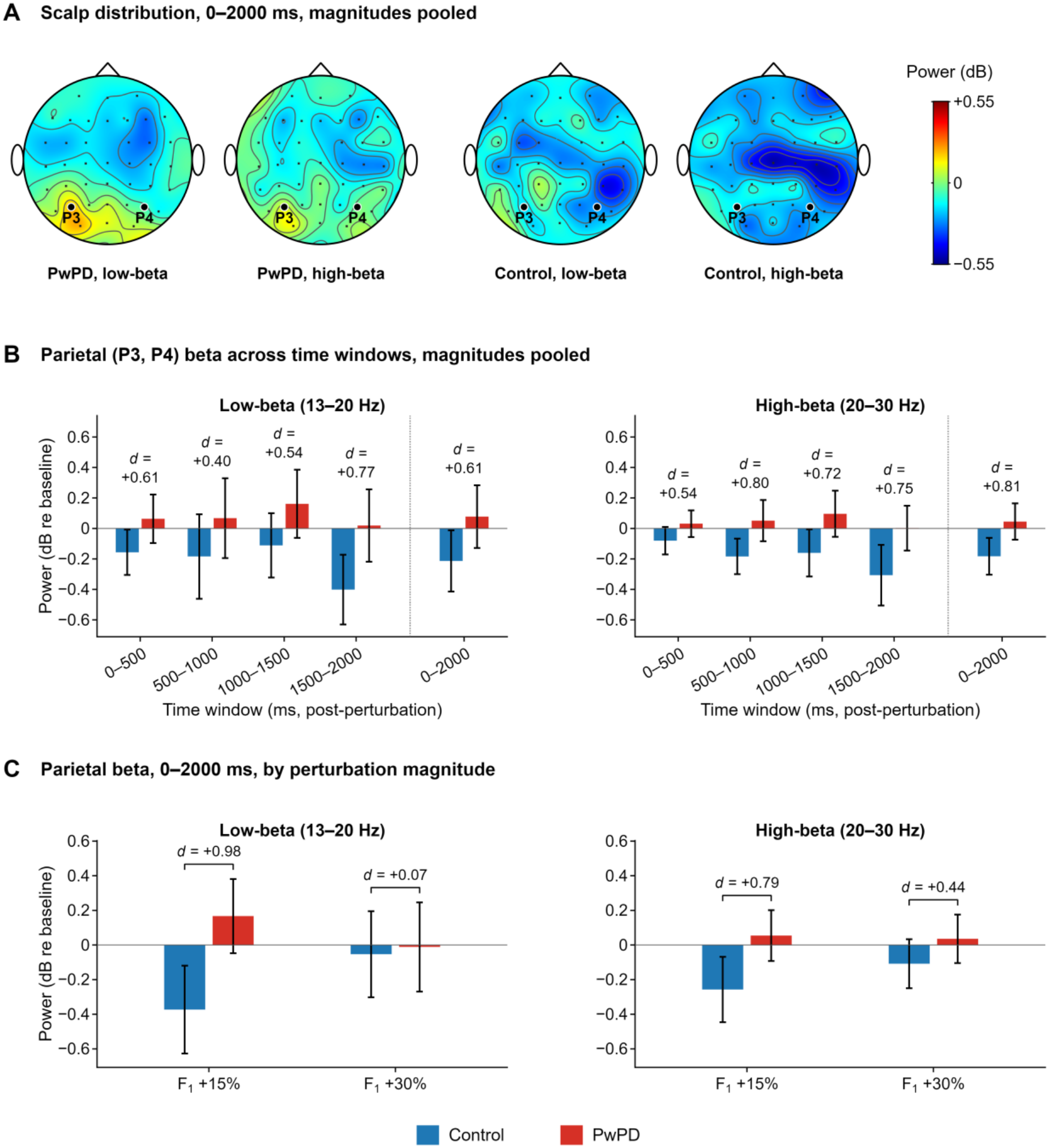
Parietal beta power during F₁ perturbations (dB vs. baseline). (A) Low- and high-beta topographies by group, 0–2000 ms, magnitudes pooled. (B) P3/P4 power across 500-ms windows and 0–2000 ms. (C) P3/P4 power by magnitude. Bars: mean, 95% CI.

*F₁ Connectivity (wPLI).* Connectivity was lower in PwPD in two connections. Central (C3–C4) delta connectivity (*M* = 0.130 vs. 0.215; *d* = −1.19) survived FDR correction in the ANOVA (*F*(1, 40) = 14.90, *P* < 0.001, *q* = 0.018) and approached it in the covariate-adjusted LME (*P* = 0.001, *q* = 0.056). Right inferior frontal–central low-beta connectivity (F8–C4; *M* = 0.161 vs. 0.221; *d* = −1.02) survived correction in the LME (*P* < 0.001, *q* = 0.028) but not in the ANOVA (*F*(1, 40) = 10.89, *P* = 0.002, *q* = 0.092). Neither effect depended on magnitude (Group × Magnitude, *P* ≥ 0.082) (Fig. 3C–F). The delta C3–C4 difference was preserved after evoked-response removal (*d* = −1.15) but attenuated at 500–1000 ms (*d* = −0.42; Group × Window, *P* = 0.105), whereas F8–C4 persisted (*d* = −0.64; *P* = 0.394). Both effects were robust to trial count (*P* = 0.001 and *P* < 0.001).

### 3.3 RQ3: Brain–clinical and brain–behavior coupling

Greater motor severity (MDS-UPDRS-III) was associated with higher F8–P4 high-beta connectivity during *f₀* +100 cents (*r* = 0.74, *q* = 0.020), and more severe VHI with weaker Fp2–C4 low-beta connectivity during F₁ +15% (ρ = −0.73, *q* = 0.033). Neither survived FDR correction without PwPD05 and PwPD13 (*q* = 0.057 and 0.075). Among domain-matched dysarthria subscales, worse articulation was associated with weaker C4–P4 high-beta connectivity during F₁ +30% (*r* = −0.70, *q* = 0.017), but not after outlier exclusion (*q* = 0.171).

Brain–behavior associations were sparse in both groups. The only PwPD association consistent across both analyses linked stronger Fp2–C4 low-beta connectivity to stronger compensation during F₁ +15% (early epoch: ρ = −0.74, *q* = 0.035; *r* = −0.74, *q* = 0.049). Group differences in correlation did not replicate across analyses.

## 4. Discussion

To our knowledge, this is the first study to examine oscillatory power and connectivity during sustained *f₀* and F₁ perturbations in PD, investigating phonatory and articulatory feedback control within the same participants. Our findings reveal distinct patterns of altered neural connectivity across the two subsystems, despite comparable behavioral compensation between groups. Importantly, group differences emerged primarily in functional connectivity rather than local oscillatory power, highlighting the relevance of network-level coordination to understanding speech motor control in PD.

Behaviorally, responder heterogeneity was similar across groups. Such variability is a recognized characteristic of auditory feedback responses in neurotypical speakers,^20,74,75^ with following responses occurring more frequently when perturbation direction is predictable.^76^ This heterogeneity may partly explain the absence of group differences in directional compensation.

Irrespective of response direction, PwPD produced larger peak responses. For *f₀*, this is consistent with greater reliance on auditory feedback control^19^ and the larger off-medication pitch responses reported in reflexive studies,^10,11,13,14^ although the effect was sensitive to outlier exclusion. For F₁, larger peak responses contrast with the reduced formant compensation reported in PD^14^ and may reflect altered responsiveness to auditory perturbations rather than enhanced corrective behavior.

Neurally, during phonatory feedback control, PwPD showed increased left frontopolar–right inferior frontal delta connectivity, consistent with our prediction of altered frontal connectivity. Delta oscillations have been implicated in auditory error monitoring and the temporal coordination of speech,^42,43,77^ while increased frontal recruitment during speech production in PD has been interpreted as compensatory.^9,11^ Increased frontal delta coupling may therefore represent greater engagement of networks monitoring auditory feedback, consistent with a shift toward feedback-dependent speech motor control in PD.^19^

In contrast, articulatory feedback control was characterized by reduced central delta and right inferior frontal–central low-beta connectivity. This partly supports our predictions.

Reduced fronto-central coupling aligns with resting-state evidence linking weaker left inferior frontal–somatomotor beta connectivity to poorer articulation in PD.^56^ Right ventral premotor and inferior frontal regions^15^ are implicated in formant compensation, and reduced F8–C4 coupling may reflect impaired coordination between right frontal feedback-control and sensorimotor regions required for articulatory updating.

The observed alterations in beta connectivity are relevant given the established role of beta oscillations in motor-state maintenance and updating.^47,48^ In PD, abnormal cortico–basal ganglia beta dynamics^44,46^ accompany reduced movement-related beta desynchronization.^78^ Although our findings cannot establish basal ganglia involvement, they extend evidence of altered beta-band coordination to sensory-guided speech motor control. Thus, increased frontal engagement during phonatory control may reflect greater reliance on auditory error monitoring, whereas reduced frontal–sensorimotor coordination during articulatory control may reflect less efficient integration of auditory feedback into ongoing motor commands. Altered connectivity despite comparable compensation suggests that similar behavioral outcomes can rely on different patterns of neural coordination.

Brain–behavior associations further supported the functional relevance of fronto-central beta connectivity. In PwPD, stronger right fronto-central (Fp2–C4) low-beta connectivity was associated with greater compensation during F₁ +15% and, less robustly, with lower perceived voice handicap. This suggests that preserved fronto-central beta coupling may support feedback control in PD. Given evidence linking oscillatory dynamics to individual differences in speech motor adaptation^79,80^ and speech phenotype,^81^ these associations may help explain heterogeneous speech impairment in PD.

This study has some limitations. First, connectivity effects survived correction in only one model each and require independent replication. Furthermore, differences in perturbation units and magnitudes, together with condition-specific analysis, precluded a direct group statistical comparison across subsystems. Second, scalp-level connectivity cannot establish the anatomical generators or directionality of neural interactions. Residual speech-related muscle activity also cannot be entirely excluded, despite reduced sensitivity of wPLI to zero-lag coupling^82^ and ICA-based artifact removal. Third, the short connectivity analysis window limits interpretation of delta activity and its relationship with later behavioral responses.

Future studies should investigate whether these connectivity patterns vary with disease severity and dopaminergic medication, given the likely underrepresentation of more severe cases after overnight withdrawal. Separate sessions for phonatory and articulatory perturbations would allow extensive sampling and adaptation-preserving baselines to examine the adaptation deficits reported in PD.^26,27^ Source-space analyses and multimodal neuroimaging could localize these effects.

In conclusion, this study demonstrates that AAF control in PD is associated with changes in neural connectivity rather than in local oscillatory power. Increased frontal delta connectivity during phonatory perturbations and reduced central delta and fronto-central low-beta connectivity during articulatory perturbations reveal distinct patterns of neural organization underlying sensory-guided speech in PD. These findings highlight the importance of network-level coordination and suggest that phonatory and articulatory feedback control represent potentially distinct dimensions of speech motor dysfunction that warrant separate consideration in mechanistic and clinical investigations.

## Acknowledgments

This work was supported by a grant from the University of Reading (United Kingdom) (ref DRC24-023). The authors would like to thank Parkinson’s UK for their help with participant recruitment, and all participants who took part in the study.

## Authors’ Roles

(1) Research project: A. Conception, B. Organization, C. Execution; (2) Statistical analysis: A. Design, B. Execution, C. Review and critique; (3) Manuscript preparation: A. Writing of the first draft, B. Review and critique.

Miriam Huárriz Gúrpide: 1A, 1B, 1C, 2A, 2B, 3A

Hafsa Malik: 1B, 1C, 3B

Arpita Bose: 1A, 3B

Fatemeh Mollaei: 1A, 1B, 2A, 2C, 3B

## Financial Disclosures of All Authors

All authors report having no financial disclosures.

## Notes

### Competing Interest Statement

The authors have declared no competing interest.

