## Supplemental Table 1 for "Altered neural connectivity of phonatory and articulatory control during speech in Parkinson’s disease"

**Table S1**. *Perceptual ratings of dysarthria features in participants with Parkinson's disease*

| Subsystem | Parameter | Feature | Participant (PwPD) | | | | | | | | | | | | | | | | | | | | | Sum |
|---|---|---|---|---|---|---|---|---|---|---|---|---|---|---|---|---|---|---|---|---|---|---|---|---|
| | | | **01** | **02** | **03** | **04** | **05** | **06** | **07** | **08** | **09** | **10** | **11** | **12** | **13** | **14** | **15** | **16** | **17** | **18** | **19** | **20** | **21** | |
| **Respiration** | | Audible breathing | 3 | 3 | 1 | 3 | 5 | 3 | 7 | 3 | 5 | 3 | 3 | 3 | 1 | 1 | 3 | 5 | 5 | 5 | 5 | 3 | 3 | 73 |
| | | Stridor | 1 | 1 | 1 | 1 | 1 | 1 | 3 | 1 | 3 | 1 | 1 | 1 | 1 | 1 | 1 | 1 | 1 | 1 | 1 | 1 | 1 | 25 |
| | ***Subtotal*** | | **4** | **4** | **2** | **4** | **6** | **4** | **10** | **4** | **8** | **4** | **4** | **4** | **2** | **2** | **4** | **6** | **6** | **6** | **6** | **4** | **4** | |
| **Phonation** | *Intensity* | Monoloudness | 3 | 3 | 3 | 1 | 1 | 1 | 1 | 1 | 1 | 3 | 1 | 3 | 1 | 1 | 3 | 3 | 3 | 3 | 3 | 5 | 1 | 45 |
| | | Excessive loudness variation | 1 | 1 | 1 | 1 | 1 | 1 | 1 | 1 | 1 | 1 | 1 | 1 | 1 | 1 | 1 | 1 | 1 | 1 | 1 | 1 | 1 | 21 |
| | | Loudness decay | 1 | 3 | 1 | 1 | 3 | 1 | 1 | 1 | 1 | 1 | 1 | 1 | 3 | 1 | 1 | 1 | 1 | 1 | 1 | 1 | 1 | 27 |
| | | Reduced loudness (throughout) | 5 | 5 | 3 | 1 | 7 | 1 | 1 | 1 | 1 | 1 | 1 | 3 | 1 | 1 | 1 | 3 | 1 | 1 | 5 | 7 | 1 | 51 |
| | *Pitch* | Low pitch | 5 | 1 | 3 | 3 | 7 | 1 | 1 | 5 | 5 | 5 | 3 | 3 | 1 | 3 | 7 | 3 | 5 | 5 | 3 | 5 | 5 | 79 |
| | | High pitch | 1 | 3 | 1 | 1 | 1 | 5 | 5 | 1 | 1 | 1 | 1 | 1 | 1 | 1 | 1 | 1 | 1 | 1 | 1 | 1 | 1 | 31 |
| | | Pitch breaks | 1 | 1 | 1 | 1 | 1 | 1 | 3 | 1 | 1 | 1 | 1 | 1 | 1 | 1 | 1 | 1 | 1 | 1 | 1 | 1 | 1 | 23 |
| | | Monopitch | 3 | 3 | 1 | 1 | 5 | 1 | 3 | 1 | 1 | 3 | 1 | 3 | 1 | 1 | 1 | 1 | 3 | 3 | 1 | 1 | 1 | 39 |
| | | Voice tremor | 1 | 1 | 1 | 1 | 1 | 1 | 1 | 1 | 1 | 1 | 3 | 1 | 1 | 1 | 1 | 1 | 1 | 1 | 1 | 1 | 1 | 23 |
| | *Quality* | Harsh | 5 | 1 | 1 | 1 | 5 | 1 | 5 | 3 | 1 | 5 | 3 | 5 | 1 | 3 | 1 | 1 | 1 | 3 | 3 | 3 | 3 | 55 |
| | | Breathy | 3 | 5 | 3 | 1 | 7 | 1 | 7 | 3 | 3 | 3 | 3 | 1 | 1 | 3 | 1 | 3 | 3 | 1 | 3 | 3 | 1 | 59 |
| | | Strain-strangled | 7 | 3 | 3 | 1 | 7 | 1 | 5 | 3 | 3 | 5 | 3 | 3 | 1 | 3 | 1 | 3 | 1 | 1 | 3 | 3 | 1 | 61 |
| | | Voice stoppages | 3 | 5 | 3 | 3 | 5 | 1 | 1 | 1 | 3 | 5 | 1 | 1 | 3 | 1 | 1 | 3 | 1 | 3 | 1 | 1 | 1 | 47 |
| | | Diplophonic | 1 | 1 | 1 | 1 | 1 | 1 | 1 | 1 | 1 | 1 | 1 | 1 | 1 | 1 | 1 | 1 | 1 | 1 | 1 | 1 | 1 | 21 |
| | ***Subtotal*** | | **40** | **36** | **26** | **18** | **52** | **18** | **36** | **24** | **24** | **36** | **24** | **28** | **18** | **22** | **22** | **26** | **24** | **26** | **28** | **34** | **20** | |
| **Resonance** | | Hypernasal (continuous) | 3 | 1 | 1 | 3 | 1 | 3 | 5 | 1 | 3 | 1 | 1 | 1 | 3 | 3 | 1 | 5 | 1 | 3 | 3 | 3 | 1 | 47 |
| | | Hypernasal (intermittent) | 1 | 1 | 1 | 1 | 1 | 1 | 1 | 1 | 1 | 1 | 1 | 1 | 1 | 1 | 1 | 1 | 1 | 1 | 1 | 1 | 3 | 23 |
| | | Nasal emission | 1 | 1 | 1 | 1 | 1 | 1 | 1 | 1 | 1 | 1 | 1 | 1 | 1 | 1 | 1 | 1 | 1 | 1 | 1 | 1 | 1 | 21 |
| | ***Subtotal*** | | **5** | **3** | **3** | **5** | **3** | **5** | **7** | **3** | **5** | **3** | **3** | **3** | **5** | **5** | **3** | **7** | **3** | **5** | **5** | **5** | **5** | |
| **Articulation** | *DDKs* | Slow | 1 | 1 | 1 | 1 | 1 | 1 | 1 | 1 | 3 | 3 | 1 | 5 | 1 | 3 | 1 | 1 | 3 | 3 | 7 | 5 | 3 | 47 |
| | | Fast | 7 | 5 | 3 | 7 | 3 | 5 | 5 | 7 | 3 | 1 | 7 | 1 | 7 | 3 | 5 | 5 | 5 | 7 | 1 | 3 | 3 | 93 |
| | | Irregular | 1 | 1 | 1 | 3 | 3 | 1 | 1 | 1 | 1 | 1 | 1 | 5 | 1 | 3 | 1 | 1 | 1 | 1 | 1 | 5 | 1 | 35 |
| | *Segments* | Prolonged phonemes | 3 | 1 | 1 | 1 | 1 | 1 | 3 | 3 | 1 | 3 | 1 | 3 | 1 | 1 | 1 | 1 | 1 | 1 | 1 | 1 | 1 | 31 |
| | | Repeated phonemes | 1 | 1 | 1 | 1 | 1 | 1 | 1 | 1 | 1 | 1 | 1 | 1 | 1 | 3 | 1 | 1 | 1 | 1 | 1 | 1 | 1 | 23 |
| | | Distorted vowels | 1 | 3 | 1 | 1 | 3 | 1 | 1 | 3 | 3 | 5 | 1 | 3 | 3 | 1 | 1 | 1 | 1 | 1 | 1 | 1 | 1 | 37 |
| | | Imprecise consonants | 1 | 1 | 3 | 1 | 3 | 3 | 3 | 3 | 3 | 3 | 3 | 5 | 5 | 1 | 1 | 1 | 3 | 3 | 3 | 3 | 3 | 55 |
| | | Weak pressure consonants | 1 | 3 | 1 | 3 | 5 | 1 | 3 | 1 | 1 | 1 | 1 | 1 | 1 | 1 | 3 | 3 | 3 | 3 | 3 | 3 | 1 | 43 |
| | | Irregular articulatory breakdowns | 1 | 5 | 3 | 1 | 7 | 1 | 1 | 1 | 3 | 5 | 3 | 1 | 3 | 1 | 3 | 3 | 1 | 3 | 3 | 1 | 3 | 53 |
| | ***Subtotal*** | | **17** | **21** | **15** | **19** | **27** | **15** | **19** | **21** | **19** | **23** | **19** | **25** | **23** | **17** | **17** | **17** | **19** | **23** | **21** | **23** | **17** | |
| **Prosody** | *Rate* | Slow rate (overall) | 1 | 5 | 1 | 1 | 7 | 1 | 3 | 1 | 1 | 3 | 1 | 5 | 3 | 3 | 3 | 3 | 1 | 3 | 1 | 5 | 1 | 53 |
| | | Fast rate (overall) | 1 | 1 | 5 | 1 | 1 | 5 | 1 | 3 | 3 | 1 | 3 | 1 | 3 | 3 | 1 | 1 | 7 | 1 | 5 | 1 | 5 | 53 |
| | | Variable rate | 1 | 3 | 3 | 1 | 3 | 3 | 1 | 1 | 3 | 1 | 3 | 1 | 3 | 1 | 1 | 1 | 1 | 1 | 3 | 1 | 3 | 39 |
| | | Gradual reduction of rate | 1 | 5 | 1 | 1 | 5 | 1 | 3 | 1 | 1 | 3 | 1 | 1 | 1 | 1 | 3 | 1 | 1 | 1 | 3 | 3 | 1 | 39 |

| | | | | | | | | | | | | | | | | | | | | | | | | |
|---|---|---|---|---|---|---|---|---|---|---|---|---|---|---|---|---|---|---|---|---|---|---|---|---|
| | | Gradual increase of rate | 1 | 1 | 3 | 1 | 1 | 3 | 1 | 1 | 1 | 1 | 1 | 1 | 1 | 1 | 1 | 1 | 3 | 1 | 3 | 1 | 3 | 31 |
| | | Short phrases | 1 | 3 | 1 | 1 | 7 | 1 | 1 | 1 | 1 | 1 | 1 | 1 | 1 | 1 | 1 | 1 | 1 | 1 | 1 | 1 | 1 | 29 |
| | | Short rushes of speech | 1 | 3 | 1 | 1 | 7 | 1 | 1 | 1 | 1 | 1 | 1 | 1 | 1 | 1 | 1 | 1 | 3 | 1 | 1 | 1 | 1 | 31 |
| | *Stress* | Reduced stress | 3 | 3 | 1 | 1 | 5 | 1 | 3 | 3 | 3 | 3 | 1 | 3 | 1 | 1 | 1 | 1 | 1 | 3 | 3 | 1 | 1 | 43 |
| | | Excess and equal stress | 1 | 1 | 1 | 1 | 1 | 1 | 1 | 1 | 1 | 1 | 1 | 1 | 1 | 1 | 1 | 1 | 1 | 1 | 1 | 1 | 1 | 21 |
| | | Prolonged intervals/silences | 1 | 1 | 1 | 1 | 5 | 1 | 1 | 1 | 1 | 1 | 1 | 1 | 1 | 1 | 1 | 1 | 1 | 3 | 1 | 3 | 1 | 29 |
| | *Intonation* | Lack of intonational contour | 3 | 3 | 3 | 1 | 5 | 1 | 1 | 3 | 1 | 3 | 1 | 3 | 3 | 1 | 1 | 1 | 3 | 3 | 1 | 3 | 1 | 45 |
| | | Irregular intonation | 1 | 1 | 1 | 1 | 3 | 1 | 1 | 1 | 3 | 1 | 1 | 1 | 3 | 1 | 3 | 1 | 3 | 1 | 1 | 1 | 3 | 33 |
| | ***Subtotal*** | | **16** | **30** | **22** | **12** | **50** | **20** | **18** | **18** | **20** | **20** | **16** | **20** | **22** | **16** | **18** | **14** | **26** | **20** | **24** | **22** | **22** | |
| **Total score** | | | **82** | **94** | **68** | **58** | **138** | **62** | **90** | **70** | **76** | **86** | **66** | **80** | **70** | **62** | **64** | **70** | **78** | **80** | **84** | **88** | **68** | **1634** |
| Severity | | | MM | Mod | Mild | WNL | Sev | Mild | MM | Mild | Mild | MM | Mild | MM | Mild | Mild | Mild | Mild | Mild | MM | MM | MM | Mild | |
| Dysarthria type | | | Hypo | Hypo | Hypo | — | Hypo | Hypo | Hypo | Hypo | Hypo | Hypo | Hypo | Hypo | Hypo | Hypo | Hypo | Hypo | Hypo | Hypo | Hypo | Hypo | Hypo | |

*Table S1.* Perceptual ratings of hypokinetic dysarthria features for each participant with Parkinson's disease (PwPD01–PwPD21), scored from *The Rainbow Passage*[1] on a 1–7 scale (higher scores indicate greater severity). Subtotals sum features per speech subsystem; total, all features. Sum, total across participants for each feature. DDKs, diadochokinetic rates. Severity (total score): WNL, within normal limits (≤60); Mild, 61–78; MM, mild-to-moderate, 79–90; Mod, moderate, 91–100; Sev, severe, >100. Hypo, hypokinetic dysarthria.
